# Delayed Onset of Feeding Alters Nematode Biology and Host Interaction, Biasing Sex Determination in *Heterodera schachtii*

**DOI:** 10.64898/2026.12.17.774998

**Authors:** Muhammad Usman Ijaz, Muskan Islam, Sabarna Bhattacharyya, Florian M.W. Grundler, Shamim Hasan

## Abstract

Cyst nematodes such as *Heterodera schachtii* cause major crop losses by inducing syncytial feeding sites in host roots. Sexual fate depends largely on feeding-site quality: favorable nutrition promotes female development, whereas adverse conditions favor males. As second-stage juveniles (J2s) cannot feed before establishing a feeding cell, they rely on maternally derived lipid reserves during the pre-parasitic phase. Extending the interval between hatching and invasion may therefore alter J2s motility, behavior, gene expression, pathogenicity, host responses and reproductive development. We experimentally prolonged this phase by delaying feeding onset of *H. schachtii* J2s for six days before inoculating *Arabidopsis thaliana*. Delayed-feeding J2s showed enhanced motility and host finding (27 %) and root invasion rates (20 %), whereas the time required to initiate a feeding site after invasion was unchanged. They also had higher transcript levels of the metabolic regulator *mTOR* and the effector *NMAS-1*, and lower levels of cellulase and the subventral gland regulator *SUGR-1*. Roots infected with delayed-feeding J2s showed stronger induction of the defense-associated genes *JAZ10*, *ACS2*, *NPR1* and *PAD3*. Female-associated syncytia and the resulting females were smaller, and sexual differentiation shifted toward males, although the total number of established nematodes did not change significantly. Thus, a prolonged pre-parasitic phase has opposing effects at successive stages of parasitism. It enhances host seeking and invasion, but it coincides with stronger host defense and reduced feeding-site and female development. The resulting male-biased sex ratio links the pre-infection history of juveniles to later host interaction. Environmental conditions that prolong the interval between hatching and feeding may thus influence population development by shifting the balance between early invasion and later reproductive success.

## Introduction

Plant-parasitic cyst nematodes such as *Heterodera schachtii* are destructive root pathogens that reprogram host cells to form specialized feeding structures known as syncytia. After hatching, second-stage juveniles (J2s) must locate and penetrate a host root, migrate toward the vascular cylinder and select an initial syncytial cell. The developing syncytium becomes their sole source of nutrition and development for the remainder of the life cycle. Cyst nematodes are sexually dimorphic: juveniles supported by large, metabolically active syncytia generally develop into sedentary females, whereas those associated with less favorable feeding sites more frequently develop into males. The balance between female and male development is therefore an important determinant of nematode reproduction and population growth. Sex determination in cyst nematodes is influenced by genetic factors together with environmental and nutritional signals encountered during parasitism [1–3]. In particular, the quantity and quality of nutrients supplied by the syncytium, host resistance, and local defense responses influence sexual fate. Favorable, nutrient-rich feeding sites promote female development, whereas nutrient limitation and defense-associated conditions favor male development [4, 5]. Transcriptomic comparisons support this relationship: female-associated syncytia are enriched in metabolic and cell-wall biosynthetic functions, whereas male-associated syncytia show stronger signatures of defense, nutrient deficiency, and starvation [6, 7]. Females also have substantially higher nutritional requirements, consuming approximately 29 times more food than males during development [5].

Although these studies establish the importance of post-invasion feeding conditions, the possible contribution of the nematode’s pre-infection nutritional history remains largely unexplored. Between hatching and the onset of feeding, J2s are non-feeding and depend on finite internal reserves, particularly stored lipids, to support survival, locomotion, host location, and invasion. The duration of this pre-parasitic phase can vary depending on host availability and soil conditions. Prolonging it is therefore expected to increase energy expenditure before feeding begins, potentially influencing both host-seeking behavior and the juvenile’s subsequent interaction with the host. Studies in plant-parasitic nematodes have linked reserve utilization with changes in motility and infectivity, while work in *Caenorhabditis elegans* shows that food deprivation modifies locomotion and chemotactic search strategies [8–10].

We therefore hypothesized that extending the pre-parasitic phase would influence not only host-seeking and invasion but also the subsequent establishment of parasitism. Juveniles entering roots after a prolonged non-feeding period may adjust their behavior and expression of metabolic and effector genes. These changes could alter the host response and the development of the syncytium, thereby affecting the nutritional conditions that determine female or male development. Under this model, the nematode’s pre-infection nutritional history and the host-derived signals received after feeding begins represent successive and potentially interconnected influences on sexual fate.

To examine this possibility, we experimentally delayed feeding onset in *H. schachtii* J2s for six days before inoculation onto Arabidopsis thaliana. We compared delayed-feeding and freshly hatched juveniles in terms of motility, host invasion, timing of initial syncytial cell induction, and expression of selected metabolic and effector genes. We subsequently examined host defense-gene activation, female-associated syncytium development, female growth, and sex ratio. By integrating these behavioral, molecular, and developmental responses, we aimed to determine whether a prolonged pre-parasitic phase alters the balance between early host entry and subsequent parasitic development and thereby contributes to environmental sex determination in cyst nematodes.

## Materials and Methods

### Plant Material and Growth Conditions

*Arabidopsis thaliana* (Col-0) seeds were surface-sterilized by immersion in 2% (w/v) sodium hypochlorite for 3 minutes, followed by treatment with 70% (v/v) ethanol for 5 minutes. Seeds were rinsed five times with sterile distilled water and air-dried on autoclaved Whatman filter paper for 2–4 hours. The sterilized seeds were then stored at 4 °C until use. For seedling preparation, seeds were sown on Petri dishes containing agar-solidified modified Knop’s medium, at a density of two seeds per plate. Seedlings were maintained in a controlled growth chamber at 23–25 °C under long-day conditions (16 hours of light / 8 hours of dark) for approximately 12 days to ensure uniform root development. Only seedlings showing healthy morphology and consistent growth were selected for subsequent inoculation assays.

### Nematode Preparation

A standardized *H. schachtii* population maintained on mustard roots served as the source for all experimental assays. Approximately 300 mature nematode cysts were harvested and induced to hatch via a modified Baermann funnel method. Before use, all components of the funnel setup were sterilized by autoclaving. The cysts were then introduced into the funnel containing a 3 mM zinc chloride (ZnCl₂) solution, which served as the hatching stimulant, and maintained in complete darkness at 25 °C. Second-stage juveniles (J2s) were collected at intervals over a four-day period.

Freshly hatched J2s were separated into two treatment groups. For the starvation treatment, juveniles were maintained in sterile distilled water for six days prior to inoculation. In parallel, the control group consisted of J2s used immediately after hatching without delay. The juvenile preparation procedure was repeated independently for each biological replicate to ensure experimental reproducibility.

### Infection Assay

Infection assays were carried out using a modification of the protocol described by Hasan et al [11]. After hatching, second-stage juveniles (J2s) of *Heterodera schachtii* were rinsed three times with sterile water, and 60–70 juveniles were carefully pipetted onto the agar surface near the roots of 12-day-old *A. thaliana* seedlings grown on modified Knop medium. Each Petri dish contained two seedlings under sterile conditions. For every treatment group or nematode preparation, 18–20 plants were inoculated, and the experiment was performed in at least three independent biological replicates.

At 12 days post-inoculation (dpi), nematode development was evaluated by counting the number of female nematodes per plant using a stereomicroscope (Leica Microsystems). For further structural assessment, 40-50 females and their associated syncytia were randomly chosen and imaged using an M165C dissecting microscope equipped with LAS software. Each structure was outlined manually, and the projected area was quantified automatically

### Motility and Invasion Assays

A motility assay was performed to assess the host-finding ability of the two *H. schachtii* juvenile (J2) populations. Petri dishes containing agar medium were marked with concentric rings at defined distances from the center (2.5 cm, 5 cm, and 10 cm), while the outermost zone contained small sections of 12-day-old *A. thaliana* roots serving as attractant tissue (**Fig S1**). Approximately 50–70 J2s were placed at the center of each plate (ring 1), and three to five plates were used per biological replicate. The number of nematodes present within each ring was recorded at regular time intervals (every 30–60 min) over a period of 2–3 h. Motility was quantified as the percentage of J2s present in each ring relative to the total number of nematodes per plate. The experiment was repeated three times independently.

Root invasion efficiency of the *H. schachtii* juvenile population was assessed using 12-day-old *A. thaliana* Col-0 seedlings [12]. For each treatment, 18-20 plants were inoculated with a precisely counted suspension of 50–70 J2s per plate. One group received juveniles that had undergone a 6-day feeding delay (starved population), whereas the control group was inoculated with freshly hatched J2s from the same batch.

To enable accurate quantification of infection success, the initial number of J2s applied to each plate was recorded before inoculation. At 2 dpi, plates were examined under a stereomicroscope to determine the number of juveniles that successfully penetrated the roots. Invasion rate was calculated as the percentage of invading nematodes relative to the initial inoculum. The assay was repeated independently three times for both nematode populations.

### RT-qPCR

Total RNA was extracted from both Arabidopsis root tissues and nematode samples separately using the Quick-RNA Miniprep Kit (Zymo Research), following the manufacturer’s protocol. Any contaminating genomic DNA was removed with the DNA-free Removal Kit (Ambion). The RNA concentration was checked with a NanoDrop (Thermo Fisher Scientific), and reverse transcription was performed using a High Capacity cDNA Reverse Transcription Kit (Life Technologies), as per the manufacturer’s instructions. The quantitative PCRs were carried out in a volume of 20 μl comprising 10 μl of Fast SYBR Green qPCR MasterMix with 0.5 μl of forward primer, 0.5 μl of reverse primer (10 μM), water, and 1 μl of cDNA (c.100 ng), respectively. The qPCR analysis was conducted using a StepOne Plus Real-Time PCR (Applied Biosystems) system based on a two-step amplification protocol [13], with the following cycling conditions: 95°C for 3 min followed by 40 cycles of 95°C for 10 s and 60°C for 30 s. For each sample run, a melt-curve analysis was done following 95°C for 15 s, 65–95°C with 0.5°C incremental progress yielding a single peak. As a negative control, a water-containing nontemplate reaction was included. The transcript abundance of targeted genes was computed from three biological replicates per treatment, with three technical replicates for each biological sample.

For Arabidopsis transcript analyses, both *EF1α* (ELONGATION-FACTOR-1α ) and *TUB2* (*TUBULIN-2*) served as the housekeeping genes, and the geometric mean of their transcript abundances was used to normalize the data. For *EF1α*, we used primer sequences previously published by Zhao et al. (2012) [14]. In nematode samples, *ACT-2* was used for normalization. Relative gene expression levels were determined by normalizing CT values to the respective endogenous controls. Data were normalized to the expression levels in uninfectedd Col-0 roots for plants and freshly hatched nematodes in case of juveniles. The gene-specific primer pairs used for RT-qPCR are provided in **Table S1**.

## Results

### 3.1 Delayed onset of feeding shifts the sex ratio of nematodes toward males

To assess whether a prolonged pre-parasitic phase influences the sexual fate of developing nematodes, we compared freshly hatched J2s against J2s whose feeding onset was experimentally delayed by six days in sterile water, inoculating both populations onto wild-type *A. thaliana*. Plants were grown on agar plates under sterile conditions for 12 days, until roots had spread throughout the plates, before inoculation with 70 to 75 J2s per root system. The number of female and male nematodes was counted at 14 dpi.

The results show that delayed-feeding J2s developed into significantly fewer females and more males as compared to freshly hatched J2s. In contrast, the difference in the total number of nematodes that established infection was non-significant **(Fig 1)**. This result indicates that extending the pre-parasitic phase biases nematode sexual fate toward the less energy-demanding male phenotype.

**Fig 1:**
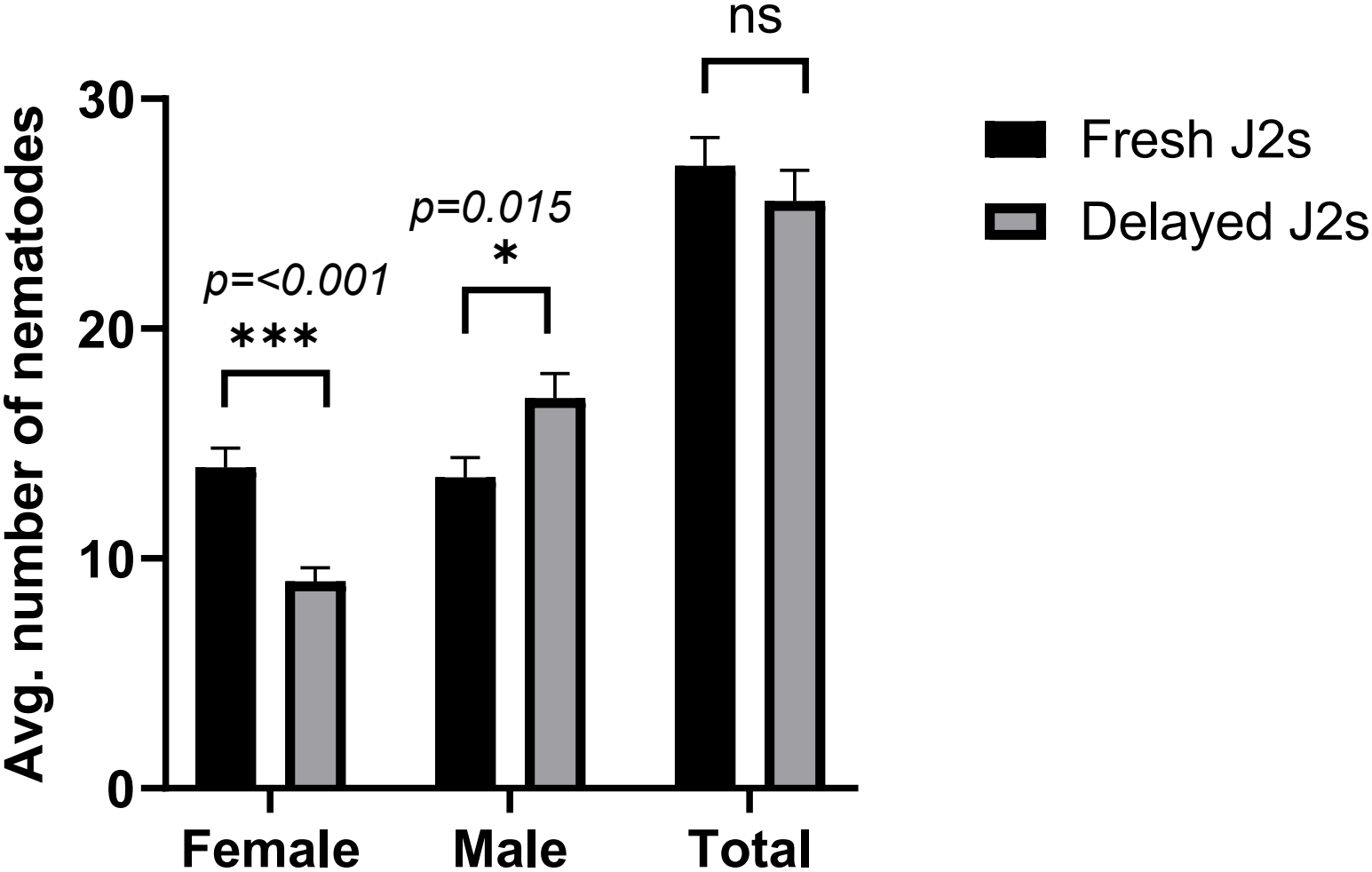
Delayed-feeding nematodes produced significantly more males relative to females than freshly hatched nematodes. The graph illustrates the average number of females, males and total nematodes that developed in Col-0 Arabidopsis roots at 12 dpi. Bars represent mean ± SE for three independent biological replicates. Data was analyzed using two-tailed Welch’s t-test. Asterisks indicates *p* < 0.05.

### 3.2 Delayed onset of feeding enhances nematode motility over time

To identify the stage of the infection process at which delayed feeding and freshly hatched nematodes begin to diverge in behavior, we compared their exploratory and host-finding activities. For this assay, 50–60 second-stage juveniles (J2s) were placed at the center of a 150-mm Petri dish marked with four concentric rings (**Fig S1**), with *Arabidopsis thaliana* plants positioned at the outermost ring as an attractant. At 30-minute intervals over a 2-hour period, the number of nematodes that migrated to the outer rings was recorded (**Fig 2a**–**d**). Delayed-feeding nematodes showed a progressive increase in motility over time and, by the 2-hour time point, significantly more individuals had reached the outer rings compared with freshly hatched controls. These results indicate that extending the pre-parasitic phase enhances exploratory behavior and host-finding capacity in nematodes.

**Fig 2:**
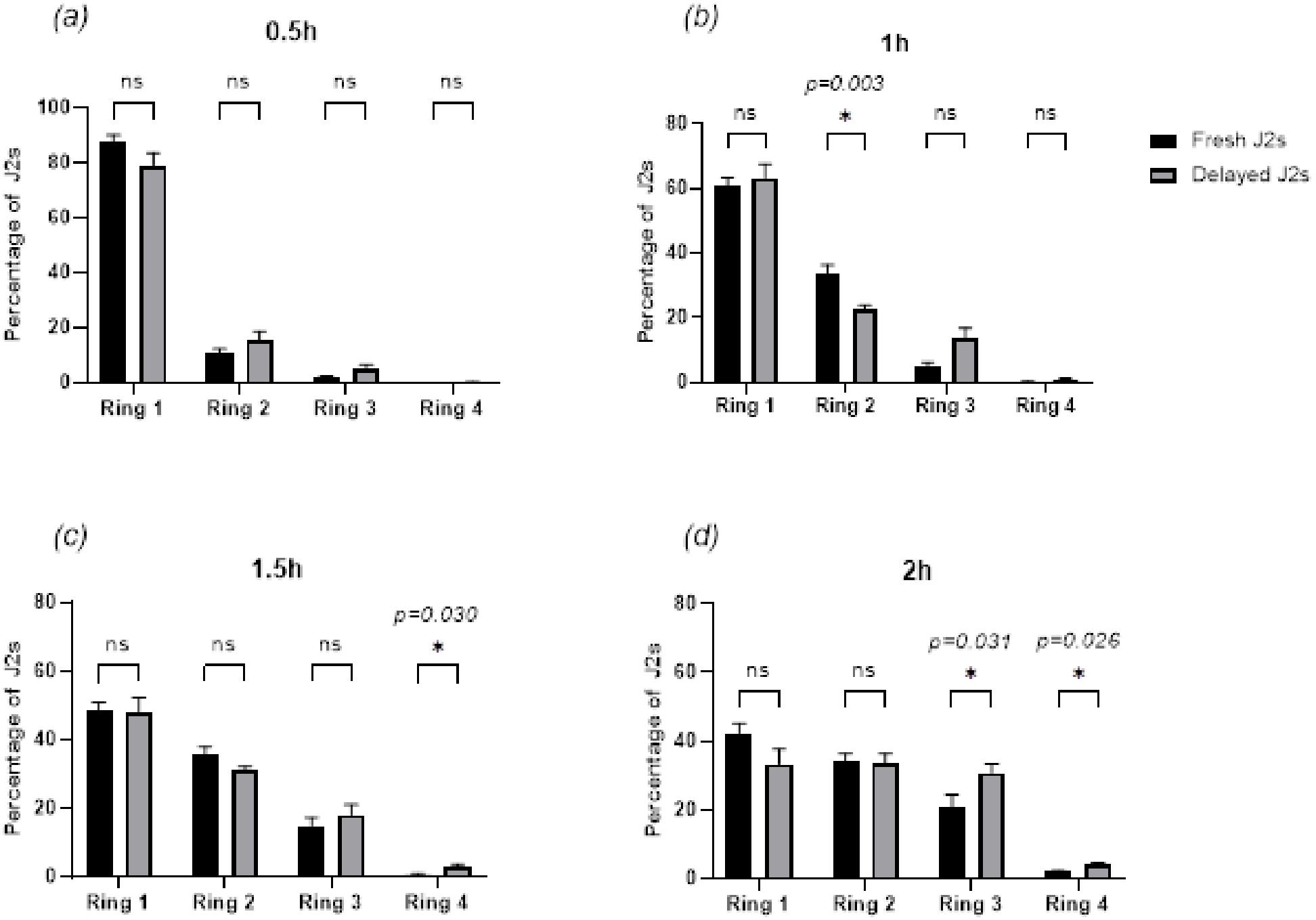
Significant differences observed in nematode motility. Data represent percentage of nematodes within rings at 4 different time points (0.5, 1.0, 1.5 and 2 hours). Enhanced motility can be observed at 2 hours. Bars represent mean ± SE for three independent biological replicates. Data was analyzed using Mann-Whitney test with Holm-Šídák correction method. Asterisks indicates *p* < 0.05.

### 3.3 Delayed onset of feeding enhances host invasion but does not affect timing of feeding site initiation

Following host discovery, the subsequent critical steps in the infection process are root penetration and the selection of the initial syncytial cell (ISC). To quantify invasion, *Arabidopsis thaliana* plants were inoculated with a precisely counted number of J2s, and the percentage of nematodes that had successfully penetrated the roots was calculated relative to the initial inoculum at 2 days post-inoculation (dpi) **(Fig 3a)**. Delayed feeding showed a significantly higher rate of root invasion as compared to the freshly hatched control nematodes.

**Fig 3:**
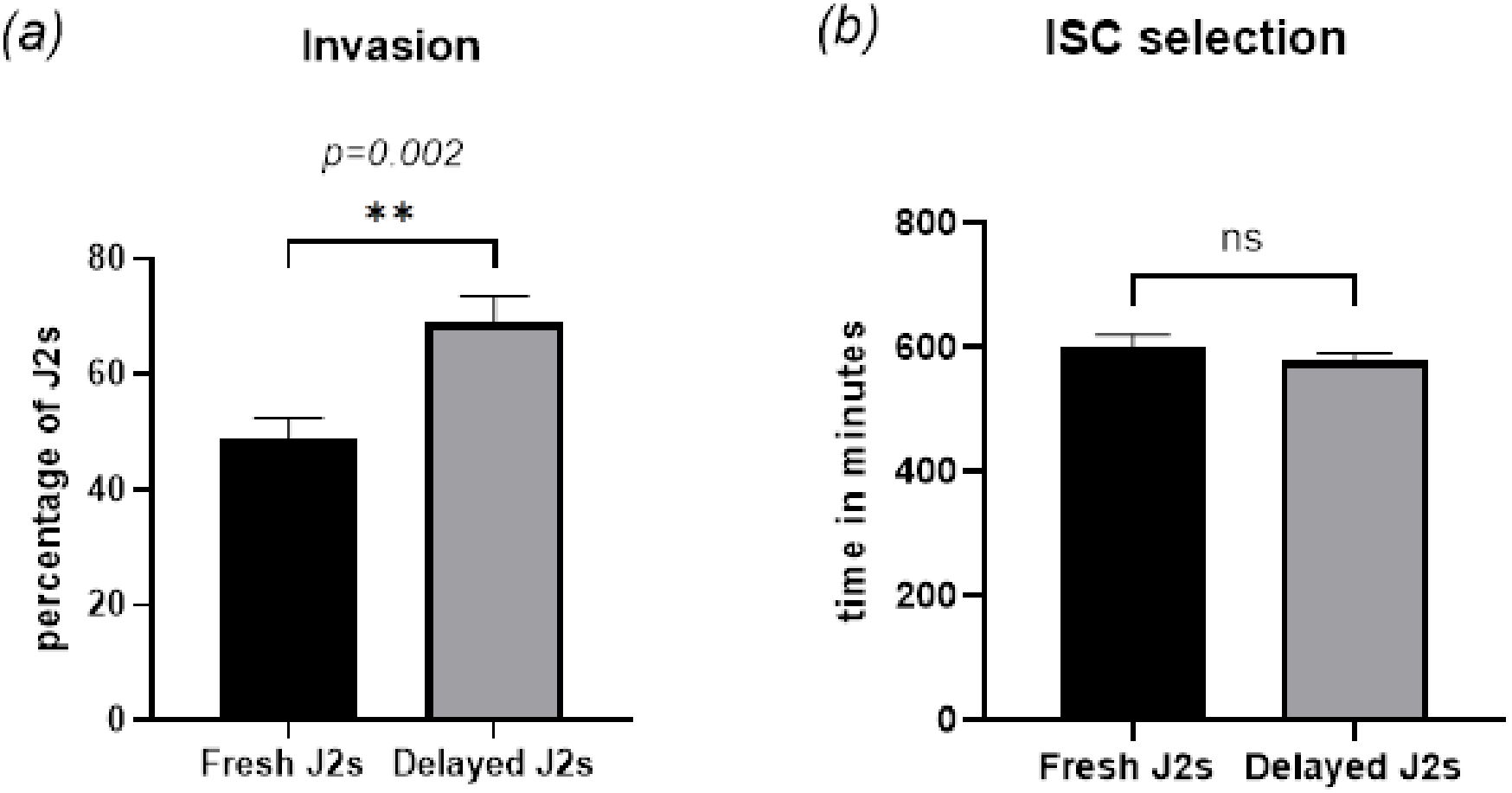
Delayed-feeding nematodes showed different invasion behaviour but no difference in ISC selection time. Graph **a)** shows invasion rate at 2dpi. with the number of inoculated nematodes set at 100 percent. Graph **b)** shows the time in minutes taken by nematodes to establish the ISC. Bar represents mean ± SE from three independent replicates. Data was analysed using two-tailed Welch’s t-test. Asterisks indicates *p* < 0.05.

To determine whether extending the pre-parasitic phase also affects the speed of feeding site initiation, we inoculated plants with 70 to 75 J2s and identified invaded nematodes at 3 hours post-inoculation. These individuals were then monitored until they established the ISC, defined by cessation of stylet movement, allowing us to measure the time interval between invasion and feeding site initiation for each population **(Fig 3b)**. No significant difference was observed between delayed-feeding and freshly hatched populations in the time required to induce the ISC.

Overall, these results demonstrate that a prolonged pre-parasitic phase significantly enhances the host penetration capacity of nematodes, while the time interval required to initiate a feeding site remains unchanged relative to freshly hatched nematodes. This suggests that the depletion of energy reserves during the pre-parasitic phase selectively accelerates the host-finding and invasion steps, without altering the developmental timeline that governs feeding site establishment after entry.

### 3.4 Delayed onset of feeding alters nematode effector and metabolic gene expression

As host-finding and invasion capabilities are closely linked to nematode transcriptional activity, we next examined whether extending the pre-parasitic phase alters expression of key effector and metabolic genes in *H. schachtii* juveniles. We focused on four genes with defined roles in parasitism and energy regulation: *NMAS-1*, a conserved effector implicated in suppression of host reactive oxygen species and targeting of autophagy; *mTOR*, a central metabolic regulator that integrates nutrient status with growth and stress responses; cellulase, a cell-wall-modifying enzyme required for host penetration; and *SUGR-1*, a regulator of subventral gland effectors that controls deployment of penetration-related virulence factors. This selection allowed us to test whether delayed onset of feeding induces a coordinated shift in both metabolic control and effector deployment that could explain the observed changes in motility and invasion.

For expression analysis, 1,500 to 2,000 J2s from each population (freshly hatched and delayed-feeding) were collected and subjected to RT-qPCR. Transcript levels of *NMAS-1*, *mTOR*, cellulase and *SUGR-1* were quantified and normalized to the nematode housekeeping gene *ACT-2*, with freshly hatched juveniles serving as the reference group and their expression levels set to 1. Delayed-feeding juveniles exhibited significantly higher expression of *NMAS-1* and *mTOR* than freshly hatched controls, whereas cellulase and *SUGR-1* were significantly downregulated in the delayed-feeding population (**Fig 4a**–**d**). Thus, prolonging the pre-parasitic phase induces a pronounced transcriptional reprogramming that combines upregulation of metabolic and protective effector functions with reduced expression of genes required for efficient cell wall modification and effector deployment.

**Fig 4:**
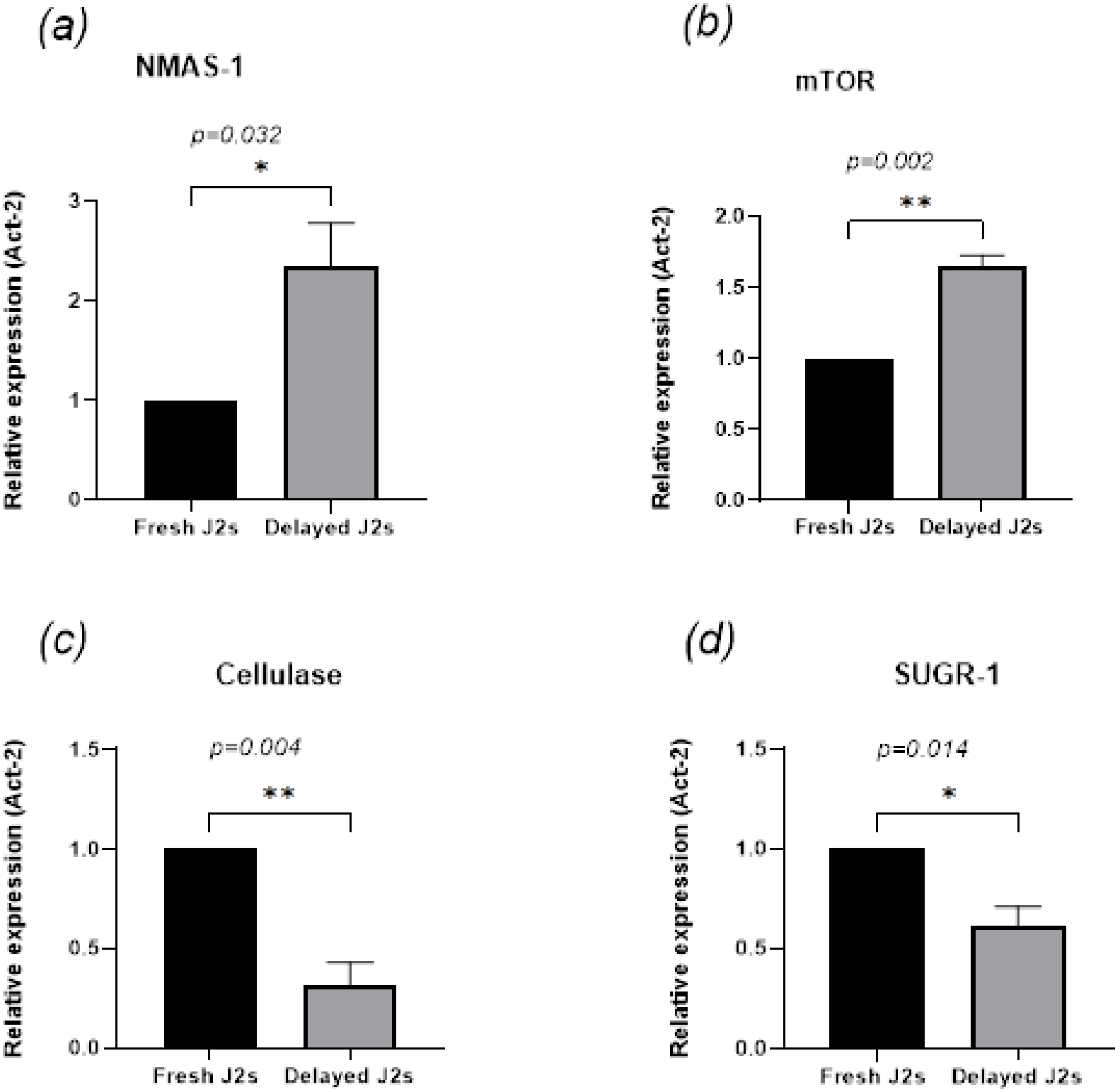
Graphs (a–d) show the relative expression of *NMAS-1*, *mTOR*, cellulase and *SUGR-1* in freshly hatched and delayed-feeding nematode populations. Expression of each gene was normalized to the nematode housekeeping gene ACT-2, with freshly hatched juveniles serving as the control group and their expression level set to 1. Data represent mean relative expression ± SE from three biological replicates (n = 3). Asterisks indicate significant differences compared with the corresponding unstarved controls (\**p* < 0.05, \*\**p* < 0.01, \*\*\**p* < 0.001; two-tailed Student’s *t*-test).

### 3.5 Robust host immune activation in the Arabidopsis host against starved nematodes

As successful parasitism requires nematodes to suppress host defenses and maintain a stable feeding site, we next assessed whether extending the pre-parasitic phase alters early immune activation in *A. thaliana* roots. We quantified the expression of key defense marker genes representing major signaling pathways: *JAZ10* (jasmonic acid signaling), *ACS2* (ethylene signaling), *NPR1* (salicylic acid signaling), and *CYP71B15/PAD3* (camalexin biosynthesis). Several hundred root segments (approximately 0.2 cm) containing infection sites were collected at 24 hours post-inoculation (hpi) from plants inoculated with either freshly hatched or delayed-feeding juveniles, and transcript abundance was analyzed by RT-qPCR. When we compared the two nematode treatments, roots infected with delayed-feeding juveniles showed significantly higher induction of *JAZ10*, *ACS2*, *NPR1* and *PAD3* than roots infected with freshly hatched juveniles (**Fig 5a**–**d**). These results demonstrate that extending the pre-parasitic phase leads to stronger activation of jasmonic acid, ethylene, salicylic acid, and camalexin pathways during the early stages of infection, consistent with an impaired ability of delayed-feeding juveniles to dampen host immune responses despite their enhanced invasion capacity.

**Fig 5:**
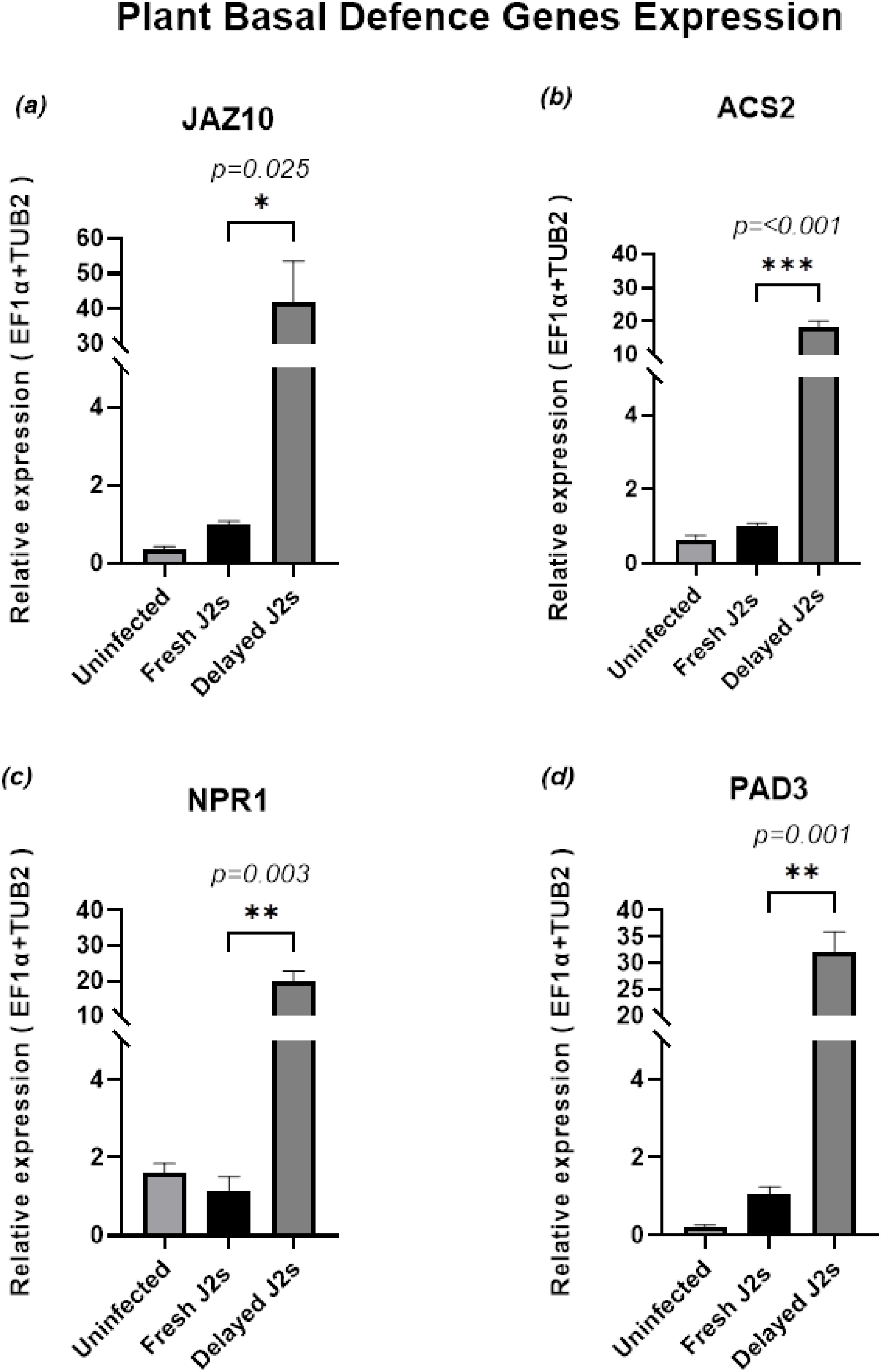
Infection with delayed-feeding nematodes increases basal defense responses. Panels (a–d) show expression of *JAZ10, ACS2, NPR1* and *PAD3* in response to infection by freshly hatched versus delayed-feeding *H. schachtii* juveniles. Root segments containing infection sites were collected at 24 hpi, and gene expression was analyzed by RT-qPCR. Expression levels were normalized to *EF1α* and TUB2, with uninfected Col-0 roots as the baseline. Data represent mean relative expression ± SE (n = 3 biological replicates). Asterisks indicate significant differences between infected samples and their uninfected controls (*p* < 0.05, *p* < 0.01, *p*\* < 0.001; two-tailed Student’s *t*-test).

### 3.6 Delayed onset of feeding reduces syncytium development and female growth

As sustained female development depends on the formation of large, metabolically active syncytia, we next examined whether extending the pre-parasitic phase affects the size of female-associated syncytia and the growth of females themselves. At 16 days post-inoculation (dpi), we measured the average size of female nematodes and their associated syncytia in plants infected with either freshly hatched or delayed-feeding juveniles. For each biological replicate, approximately 30 to 40 females and 30 to 40 corresponding syncytia were randomly selected and their outlines were quantified using a stereomicroscope.

Syncytia induced by delayed-feeding nematodes were significantly smaller than those formed by freshly hatched nematodes (**Fig 6a**). Consistent with this reduction in feeding site size, females developing on these reduced syncytia also exhibited significantly smaller body size compared with females associated with syncytia induced by freshly hatched juveniles (**Fig 6b**). These results indicate that a prolonged pre-parasitic phase compromises the ability of nematodes to establish and maintain fully developed feeding sites, and that this impairment in syncytium development is reflected in reduced female growth, which is consistent with the male-biased sex ratio observed for delayed-feeding juveniles.

**Fig 6:**
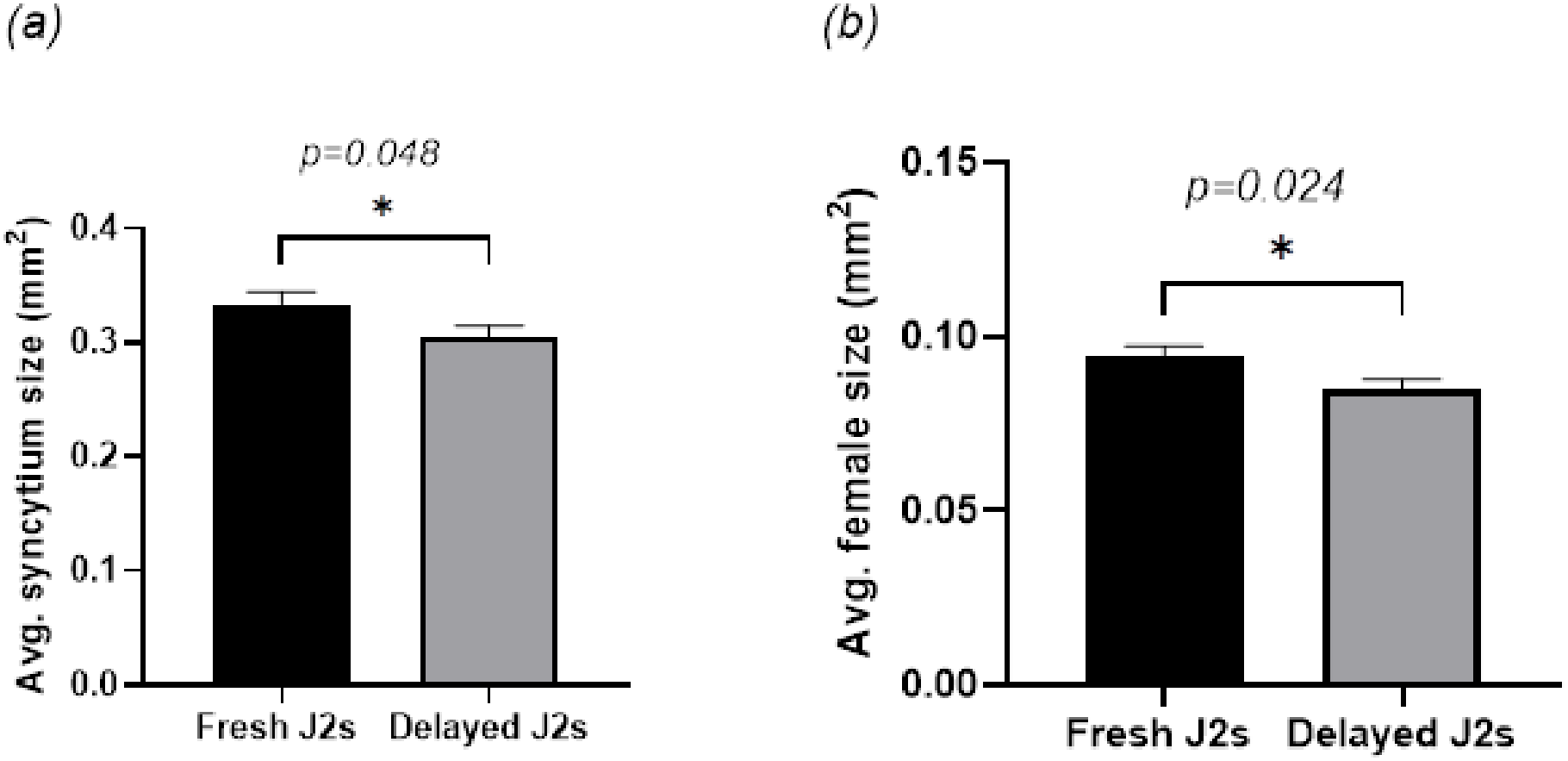
Delayed feeding formed smaller females and syncytia. Graph **a)** shows the average syncytium size and **b)** shows the average female size at 16dpi. We determined female and corresponding female-associated syncytial sizes at 12 dpi by measuring 40-50 female-syncytium pairs per biological replicate. Images were recorded on an M165C stereomicroscope (Leica Microsystems) and subsequently processed with LAS software (v.4.3) to calculate quantitative size metrics. Bar represent mean ± SE from three independent biological replicates. Data was analysed using two-tailed Welch’s *t*-test. Asterisks indicates *p* < 0.05.

## Discussion

Plant-parasitic cyst nematodes depend on successful host location, root invasion, and establishment of a metabolically active syncytium to complete their development. Our study shows that delaying the onset of feeding in *H. schachtii* juveniles alters several stages of this process. Delayed-feeding juveniles exhibited increased motility and root invasion, accompanied by differential expression of metabolic and effector genes. However, these juveniles induced stronger host defense responses, developed smaller female-associated syncytia, and produced smaller females and a male-biased sex ratio. Together, these findings suggest that the nutritional history of pre-parasitic juveniles influences the balance between early host-entry behavior and subsequent parasitic development.

Delayed onset of feeding shifted sexual differentiation toward males without significantly changing the total number of established nematodes. This indicates that the treatment primarily affected post-invasion development rather than preventing juveniles from entering or establishing within roots. Sex determination in cyst nematodes is strongly influenced by the nutritional and physiological properties of the host-derived syncytium. Favorable feeding conditions support female development, whereas nutrient deficiency, host resistance, and increased defense responses favor male development [4, 6]

The nutritional requirements of the two sexes differ considerably. Female *H. schachtii* remain sedentary, increase substantially in body volume, and require continuous access to a large and metabolically active syncytium. In contrast, males cease feeding during later development and require substantially fewer resources [5] estimated that the total food consumption of a male *H. schachtii* is approximately 29-fold lower than that of a female. Consequently, the male-biased sex ratio observed after delayed feeding is consistent with a developmental shift toward the less resource-demanding sexual pathway.

Second-stage juveniles do not feed before root invasion, so they rely entirely on finite, maternally provisioned lipid and glycogen. Studies on entomopathogenic and plant-parasitic nematodes show that infective juveniles carry substantial neutral lipid and glycogen reserves that decline over storage time, and that reductions in these reserves correlate with reduced infectivity and altered survival [15–17]. The delayed-feeding treatment is likely to increase energy expenditure before infection rather than altering external nutrition. The resulting shift toward males may help the population persist when conditions do not support the formation of large, resource-demanding female-associated syncytia.

Delayed-feeding juveniles showed progressively greater motility and a significantly higher root-invasion rate than freshly hatched juveniles. However, the time required to select the initial syncytial cell did not differ between the two groups. These findings indicate that delayed feeding primarily affects the exploratory and penetration phases of parasitism, whereas the timing of initial feeding-site selection remains comparatively stable once a juvenile has entered the root.

Nutrition-dependent behavioral plasticity has been studied extensively in *C. elegans*. Food deprivation modifies locomotion, olfactory responses, and search strategies, although the direction and magnitude of these responses depend on starvation duration and developmental stage. For example, chronic starvation produces time-dependent changes in food-search behavior, while short- and long-term food deprivation induce distinct chemotactic strategies [9, 10]. Starvation also activates conserved energy-sensing pathways that connect physiological state with neuronal activity and adaptive behavior [18, 19].

The enhanced motility of delayed-feeding *H. schachtii* is consistent with a similar state-dependent adjustment of search behavior. For a non-feeding juvenile with finite energy reserves, increasing dispersal and host-seeking activity may improve the probability of locating a root before the energetic capacity for invasion is lost. The higher invasion rate therefore does not necessarily indicate improved overall parasitic fitness. Rather, it may represent a short-term behavioral response that promotes rapid host entry while energetic resources are still sufficient for penetration.

The unchanged timing of initial syncytial cell selection further suggests that the processes regulating host-cell selection and the initiation of feeding are relatively robust to the preceding delay in feeding. Once juveniles reached the appropriate root tissue, both populations initiated the feeding site over a similar period. The major differences between the populations became apparent later, during host immune modulation, syncytium expansion, and sex-specific development.

The behavioral changes induced by delayed feeding were accompanied by substantial transcriptional reprogramming. Delayed-feeding juveniles showed elevated transcript abundance of *mTOR* and *NMAS-1,* whereas cellulase and *SUGR-1* expression was reduced. This pattern indicates that delayed feeding does not cause a uniform decrease in transcription. Instead, juveniles appear to redistribute transcriptional activity between metabolic regulation, stress-associated virulence functions, and effectors involved in host penetration and manipulation.

TOR is an evolutionarily conserved nutrient-sensing kinase that integrates information about nutrient and energy availability with metabolism, growth, development, stress responses, and behavior. Research in *C. elegans* has demonstrated that TOR signaling contributes to nutritional regulation of development, metabolism, reproduction, and foraging behavior [20]. The increased abundance of *mTOR* transcripts in delayed-feeding *H. schachtii* may therefore reflect a compensatory adjustment of nutrient-sensing and metabolic processes during the prolonged pre-parasitic phase. This interpretation is consistent with the simultaneous increase in exploratory behavior and root invasion.

The increased expression of *NMAS-1* may also contribute to the early performance of delayed-feeding juveniles. NMAS1 is a conserved cyst nematode virulence effector that interacts with host ATG8 proteins, targets the host autophagy machinery, and suppresses reactive oxygen species production and immune-associated cell death [21]. Increased *NMAS-1* expression may therefore support juvenile survival during invasion or provide partial protection against oxidative stress from reserve lipid metabolism. Nevertheless, elevated expression of this single effector was insufficient to prevent the stronger activation of plant defense observed after infection by delayed-feeding juveniles.

In contrast, the reduced expression of *SUGR-1* indicates that delayed feeding may interfere with broader effector deployment. *SUGR-1* is a transcriptional regulator that binds effector promoters and controls a network of at least 58 effector genes in cyst nematodes. Its downregulation substantially reduces parasitic success, demonstrating its central importance during early infection [22]. Reduced *SUGR-1* expression, together with reduced cellulase expression, could therefore impair the coordinated delivery of proteins required for cell-wall modification, host manipulation, and suppression of plant immunity.

These expression patterns support a phase-dependent response to delayed feeding. During the host-location phase, altered metabolic regulation and increased motility promote root encounter and invasion. Following invasion, however, reduced expression of cellulase and *SUGR-1* may limit the nematode’s capacity to manipulate host cells and suppress defense responses. This distinction explains how delayed-feeding juveniles can display enhanced invasion while showing reduced success during subsequent feeding-site and female development.

Roots infected with delayed-feeding juveniles showed increased expression of *JAZ10, ACS2, NPR1,* and *PAD3,* representing jasmonic acid, ethylene, salicylic acid, and camalexin-associated defense responses, respectively. The simultaneous induction of these markers indicates broad activation of host immunity and suggests that delayed-feeding nematodes were less effective at suppressing plant defense during early parasitism.

Successful cyst nematodes must continuously manipulate host signaling, cellular metabolism, and defense to initiate and maintain a functional syncytium. Transcriptomic analysis of *H. schachtii*-induced syncytia has shown extensive reprogramming of host genes involved in primary metabolism, transport, cell-wall modification, and stress responses [7]. Moreover, male-associated syncytia are enriched in genes related to defense, nutrient deficiency, and starvation, whereas female-associated syncytia are enriched in metabolic and cell-wall biosynthetic functions [6]. The defense activation observed in the present study therefore resembles the molecular environment associated with male development.

Consistent with this interpretation, delayed-feeding nematodes induced significantly smaller female-associated syncytia, and females developing on these feeding sites were significantly smaller than those originating from freshly hatched juveniles. Previous work has established a close relationship between syncytium development and female growth. Disruption of genes required for syncytium metabolism reduces feeding-site size and restricts female development, demonstrating that the growth of females depends on the metabolic capacity of their associated syncytia [23].

These results indicate that a prolonged pre-parasitic phase compromises the ability of nematodes to establish and maintain fully developed feeding sites, and that this impairment in syncytium development is reflected in reduced female growth, which is consistent with the male-biased sex ratio observed for delayed-feeding juveniles. The increased host defense response, smaller syncytia, reduced female growth, and male-biased sex ratio thus represent interconnected outcomes of an altered host–parasite interaction rather than independent effects.

The results reveal a trade-off between early host entry and subsequent parasitic development. Delayed-feeding juveniles increased their exploratory behavior and invaded roots more efficiently, potentially compensating for the continued expenditure of finite energy reserves. After invasion, however, altered effector expression and stronger host immunity limited syncytium development and reduced the availability of resources required for female growth. The total number of established nematodes was consequently maintained, but their developmental distribution shifted toward males.

This response may be particularly relevant when juveniles remain in soil for extended periods before encountering suitable host roots. Soil moisture, temperature, host distribution, and the timing of root growth can influence juvenile movement and the rate at which internal reserves are consumed [8, 24]. Environmental conditions that prolong the pre-parasitic phase may therefore change not only the likelihood of host invasion but also nematode development after invasion.

Environmental stress and reduced resource availability have been proposed to increase the proportion of males in nematode populations, although responses can vary among species and ecological conditions [25]. The present findings extend this concept by showing that nutritional conditions experienced before host entry can influence host interaction, feeding-site development, and sexual differentiation. Pre-parasitic nutritional history should therefore be considered an important component of environmental sex determination in cyst nematodes.

Overall, delayed onset of feeding induces a coordinated response involving altered host-seeking behavior, metabolic and effector gene expression, host immune activation, and feeding-site development. This response favors rapid host invasion but reduces the ability of juveniles to establish the large and metabolically active syncytia required for female development. The resulting male-biased sex ratio links the energetic state of pre-parasitic juveniles with host defense and the nutritional quality of the syncytium, providing a mechanistic framework for understanding how pre-infection environmental conditions shape cyst nematode development and reproductive potential.

## Notes

### Competing Interest Statement

The authors have declared no competing interest.

## References

1. Ellenby C. Environmental Determination of the Sex Ratio of a Plant Parasitic Nematode. Nature. 1954;174(4439):1016–7.

2. Grundler F, Zunke U, Wyss U. Untersuchungen zur Geschlechtsdetermination bei *Heterodera schachtii*. Mitteilungen aus der Biologischen Bundesanstalt fuer Land- und Forstwirtschaft Berlin-Dahlem. 1984(223):207.

3. Trudgill D. The effect of environment on sex determination in *Heterodera rostochiensis*. Nematologica. 1967;13(2):263–72.

4. Grundler F, Betka M, Wyss U. Influence of changes in the nurse cell system (syncytium) on sex determination and development of the cyst nematode *Heterodera schachtii*: total amounts of proteins and amino acids. Phytopathology. 1991;81(1):70–4.

5. Muller J, Rehbock K, Wyss U. Growth of *Heterodera schachtii* with remarks on amounts of food consumed. Revue de Nématologie. 1981;4(2):227–34.

6. Anjam MS, Shah SJ, Matera C, Różańska E, Sobczak M, Siddique S, et al. Host factors influence the sex of nematodes parasitizing roots of *Arabidopsis thaliana*. Plant, Cell & Environment. 2020;43(5):1160–74.

7. Szakasits D, Heinen P, Wieczorek K, Hofmann J, Wagner F, Kreil DP, et al. The transcriptome of syncytia induced by the cyst nematode *Heterodera schachtii* in *Arabidopsis* roots. The Plant Journal. 2009;57(5):771–84.

8. Robinson MP, Atkinson HJ, Perry RN. The influence of soil moisture and storage time on the motility, infectivity and lipid utilization of second stage juveniles of the potato cyst nematodes *Globodera rostochiensis* and *G. pallida*. Revue Nématol. 1987;10(3):343–8.

9. Urushihata T, Takuwa H, Nishino A, Kikuchi A, Ichijo A, Obara C, et al. Food Search Strategy Changes in *Caenorhabditis elegans* under Chronic Starvation Conditions. J Exp Zool A Ecol Genet Physiol. 2016;325(7):409–14.

10. Shimizu K, Ashida K, Hotta K, Oka K. Food deprivation changes chemotaxis behavior in *Caenorhabditis elegans*. Biophys Physicobiol. 2019;16:167–72.

11. Hasan MS, Chopra D, Damm A, Koprivova A, Kopriva S, Meyer AJ, et al. Glutathione contributes to plant defence against parasitic cyst nematodes. Molecular Plant Pathology. 2022;23(7):1048–59.

12. Siddique S, Matera C, Radakovic ZS, Shamim Hasan M, Gutbrod P, Rozanska E, et al. Parasitic worms stimulate host NADPH oxidases to produce reactive oxygen species that limit plant cell death and promote infection. Science Signaling. 2014;7(320):ra33.

13. Letia S, Bhattacharyya S, Mendy B, Vothknecht UC, von Reuss SH, Inada M, et al. Ascaroside#18 promotes plant defence by repressing auxin signalling. Physiologia plantarum. 2025;177(4):e70386.

14. Zhao XA, Harashima H, Dissmeyer N, Pusch S, Weimer AK, Bramsiepe J, et al. A General G1/S-Phase Cell-Cycle Control Module in the Flowering Plant *Arabidopsis thaliana*. PLOS Genetics. 2012;8(8):e1002847.

15. Fitters PF, Griffin CT. Survival, starvation, and activity in *Heterorhabditis megidis* (Nematoda: Heterorhabditidae). Biological Control. 2006;37(1):82–8.

16. Patel M, Wright D. Glycogen: its importance in the infectivity of aged juveniles of *Steinernema carpocapsae*. Parasitology. 1997;114(6):591–6.

17. Wright DJ, Grewal P, Stolinski M. Relative importance of neutral lipids and glycogen as energy stores in dauer larvae of two entomopathogenic nematodes, *Steinernema carpocapsae* and *Steinernema feltiae*. Comparative Biochemistry and Physiology Part B: Biochemistry and Molecular Biology. 1997;118(2):269–73.

18. Ahmadi M, Roy R. AMPK acts as a molecular trigger to coordinate glutamatergic signals and adaptive behaviours during acute starvation. Elife. 2016;5:e16349.

19. Baugh LR, Hu PJ. Starvation responses throughout the *Caenorhabditis elegans* life cycle. Genetics. 2020;216(4):837–78.

20. Blackwell TK, Sewell AK, Wu Z, Han M. TOR signaling in *Caenorhabditis elegans* development, metabolism, and aging. Genetics. 2019;213(2):329–60.

21. Chen J, Chen S, Xu C, Yang H, Achom M, Wang X. A key virulence effector from cyst nematodes targets host autophagy to promote nematode parasitism. New Phytologist. 2023;237(4):1374–90.

22. Pellegrin C, Damm A, Sperling AL, Molloy B, Shin DS, Long J, et al. The SUbventral-Gland Regulator (SUGR-1) of nematode virulence. Proc Natl Acad Sci U S A. 2025;122(11):e2415861122.

23. Siddique S, Endres S, Atkins JM, Szakasits D, Wieczorek K, Hofmann J, et al. Myo - inositol oxygenase genes are involved in the development of syncytia induced by *Heterodera schachtii* in *Arabidopsis* roots. New Phytologist. 2009;184(2):457–72.

24. RHC C. Plant-nematode interactions: environmental signals detected by the nematode’s chemosensory organs control changes in the surface cuticle and behaviour. Parasite. 2008;15(3):310–6.

25. Klusmann C, Cesarz S, Ciobanu M, Ferlian O, Jochum M, Schädler M, et al. Climate-change effects on the sex ratio of free-living soil nematodes – perspective and prospect: PERSPECTIVE PAPER. Soil Organisms. 2022;94(1):15–28.

